# Dorsal and ventral mossy cells differentially regulate granule cell temporal precision and contextual integration in the hippocampal dentate gyrus

**DOI:** 10.64898/2026.12.12.773612

**Authors:** Dajung Jung, Emily Sun, Hannah Chung, Kenechukwu Michael Ogbu, Jack E Berry, Gergely Turi, René Hen, Clay Lacefield

## Abstract

The dentate gyrus (DG) subregion of the hippocampus plays an important role in spatial and episodic memory by performing pattern separation- a computational process that increases the specificity of memory encoding by creating distinct representations for similar inputs. In the neural circuit of the DG pattern separation is supported by strong inhibition from GABAergic interneurons (INs) in the DG and underlying hilus which contributes to sparse coding by dentate granule cells (GCs). In addition, the hilus also contains a unique excitatory neuron population, the hilar mossy cell (MC), which provides feedback excitation to both GCs and INs throughout the septotemporal axis of the hippocampus and thus has the potential to influence pattern separation by GCs. These highly active mossy cells have been found to be responsive to contextual changes and novelty, however the specific mechanisms by which hilar mossy cells (MCs) regulate GC responses along the septotemporal axis during behavior remain unclear. Using *in vivo* two-photon calcium imaging and optogenetics during a spatial cue task, we observed distinct MC functional properties and effects on GCs along the septotemporal axis of the hippocampus in the context of spatial experience. Both dorsal and ventral MCs (dMCs and vMCs) responded strongly to the spatial olfactory cue in a similar manner to GCs, however dMCs exhibited an additional long-latency response to spatial sensory input not present in dorsal GCs recorded simultaneously or vMCs. While optogenetic activation of both dMCs and vMCs with red-shifted excitatory opsins strongly suppressed dorsal GC population activity and cue responses, their optogenetic inactivation revealed a fundamental functional divergence: dMC inactivation triggered a modest increase in GC activity (disinhibition), whereas vMC inactivation reduced GC cue responses, reflecting the loss of long-range excitatory input to GCs from vMCs. Mossy cell-driven suppression of the GC population was mediated by active recruitment of specific subtypes of inhibitory interneurons. Specifically, PV interneurons were consistently suppressed during vMC activation, while SST interneurons displayed increased activity. Together, these results suggest a dual role of mossy cells in DG information encoding: local mossy cells sharpen the temporal profile of GC activation while distant mossy cells integrate information throughout the hippocampus to encode complex features of a context.

## INTRODUCTION

The mammalian hippocampus plays a critical role in encoding spatial and episodic memories^1^. Extending along the longitudinal axis of the temporal lobe, it contains a canonical circuit repeated in parallel along its major axis that consists of three main subregions, the dentate gyrus (DG), CA3, and CA1^2^. As the initial stage in this hippocampal “trisynaptic circuit”, the DG is thought to perform a computational role of pattern separation in order to increase the specificity of memory encoding and recall by creating distinct representations for similar inputs^3–8^. Receiving inputs primarily from sources extrinsic to the hippocampus such as the entorhinal cortex^9^, the DG performs sparse coding of hippocampal inputs aided by unique intracellular and network features of the subregion: (1) hyperpolarized membrane potentials of the principal excitatory population of the area, dentate granule cells (GCs), (2) significantly larger numbers of GCs in the layer compared with inputs from the EC and outputs to area CA3, and (3) strong inhibition from populations of interneurons both within the layer and in the underlying region the hilus^10,11^. However, despite its well-characterized architecture, fundamental questions remain regarding the function of the DG circuit during memory storage and retrieval.

Among the other unique features of the DG circuit is an additional glutamatergic cell type, a population of large and highly active excitatory neurons that reside in the hilus underlying the DG, known as hilar mossy cells (MCs)^12,13^. Mossy cells receive their primary excitatory inputs from granule cell mossy fiber axons, and send excitatory feedback to granule cells in both local and distant regions of the hippocampus. While most forebrain areas contain recurrent connections between principal excitatory neurons, which are thought to underlie attractor states utilized in memory storage, dentate granule cells typically have almost no direct recurrent synapses among themselves. However the neural circuit of GCs and MCs may serve as a specialized recurrent excitatory network in the DG. Along with the presence of prominent neuromodulatory input to MCs in the hilus, this suggests that MCs could provide state-dependent feedback amplification of behaviorally relevant signals in the DG.

In addition to providing recurrent excitation to GCs however, MCs also synapse onto inhibitory neurons in the DG and hilus which project back onto GC somata and dendrites^14^. This has raised the question as to whether the primary role of the MCs is to directly excite GCs, or to increase their inhibition which may influence sparse coding and pattern separation in the region. This notion is supported by findings that failure of mossy cell networks may contribute to seizure generation in temporal lobe epilepsy ^15,16^. Recent work has shown that optogenetic activation of MCs can dampen epileptiform activity in mouse models of chronic epilepsy^17^ while chemogenetic^18^ inactivation of mossy cells can dampen epileptiform activity in acute mouse models of the disorder. And experiments in hippocampal slices find a widespread inhibition but temporally specific excitation^18,19^, which suggests that both excitation and inhibition may play roles in different regimes of DG activation.

Another factor in understanding the function of mossy cells in DG information processing may also lie in differences between MCs in different poles of the hippocampus. Mossy cells in the ventral part of the hilus project to a specific zone of the DG inner molecular layer distinct from dorsal MCs, and several lines of evidence point to the possibility that ventral mossy cells (vMCs) provide largely excitation to dorsal GCs (dGCs), while local dorsal MCs (dMCs) primarily activate inhibition^12,20,21^. Selective excitation of distant GCs may underlie an integrative function of MCs in hippocampal information processing, as MC axons project throughout the longitudinal axis of the hippocampus and therefore may support the encoding of complex contexts. Previous work has shown the functional contribution of vMCs to GC activation and contextual memory formation *in vivo*^22^, however the temporally specific role of dorsal and ventral mossy cells in regulating granule cell activity within intact hippocampal circuits during behavior remains poorly understood.

Previously we have found that dentate granule cells reliably respond to spatial cues such as olfactory stimuli presented while mice run on a treadmill^23^. Mossy cells also show strong cue responses to tactile stimuli on a treadmill^24^, therefore the activity of MCs during these stimuli could modulate GC responses in the encoding of spatial cues during exploration. Thus, recording of neural activity during the treadmill spatial cue task presents the opportunity to examine how mossy cells modulate GC activity in response to real-world stimuli in a precise, temporally-specific manner using cell type-specific calcium imaging and optogenetics. In this work, we used two-plane calcium imaging to simultaneously record calcium activity in GCs and dMCs in the dorsal DG during spatial cue presentation. Also, we utilize mouse transgenic lines expressing Cre recombinase in mossy cells along with Cre-inducible AAV expressing red-shifted excitatory or inhibitory opsins in order to modulate activity of dorsal or ventral MCs while recording calcium activity in large populations of GCs or interneurons in the dorsal DG. By administering LED stimulation of mossy cell inputs from the dorsal or ventral hippocampus during epochs where we determine MCs to be active in response to a spatial cue, we determine their effects of MC activation or inhibition on GC cue activity. Using these precise tools for examining neural circuit dynamics during spatial exploration, we aim to better understand the specific effects of both local and distant hilar mossy cells on information processing in the dentate gyrus.

## RESULTS

### Spatial cue responses in granule cells and mossy cells

In order to understand the effects of mossy cells on granule cell encoding of environmental stimuli in the dorsal dentate gyrus, we first performed simultaneous 2-plane two-photon imaging of granule cells (GCs) and mossy cells (MCs) in the hilus immediately underlying these GCs during a treadmill spatial cue task (Fig.1A). As we have previously observed in GCs when presented with the same spatial olfactory cue (banana scent), a large fraction of spatially tuned GCs responded to the cue both in the most frequent middle location, as well when presented at a shifted location (25% track length) on intermittent laps, but did not show activity when the cue was omitted (Fig.1B). Quantitative analysis of response positions confirmed a shift in GC activity toward earlier positions during shifted cue presentation. The peak position of the population-averaged activity profile shifted from 102.00 ± 6.09 cm during regular cue presentation to 51.43 ± 6.07 cm during shifted cue presentation. Similarly, the center of mass (COM), calculated for individual cells, shifted from 97.79 ± 1.68 cm to 47.31 ± 1.78 cm; Fig. 1B, 113 cells from, 7 sessions, 7 mice). We observed cue responses in MCs that were roughly comparable to those observed in GCs (Fig.1C). Quantitative analysis further confirmed that dorsal MC responses shifted toward earlier positions when the olfactory cue was relocated. The peak position of the population-averaged activity profile shifted from 101.14 ± 4.95 cm during regular cue presentation to 41.43 ± 4.81 cm during shifted cue presentation (mean shift = −59.71 ± 6.81 cm). Also, individual cell COM shifted from 95.65 ± 1.22 cm to 45.73 ± 1.39 cm (mean shift = −49.92 ± 1.40 cm; Fig. 1C, 107 cells from 7 sessions, 7 mice). These findings suggest that the population of dMCs contains “cue cells” similar to GCs in the region. Dorsal mossy cells however, also showed a prominent second peak of activity in response to the olfactory cue which was not present in overlying GCs.

**Figure 1.**
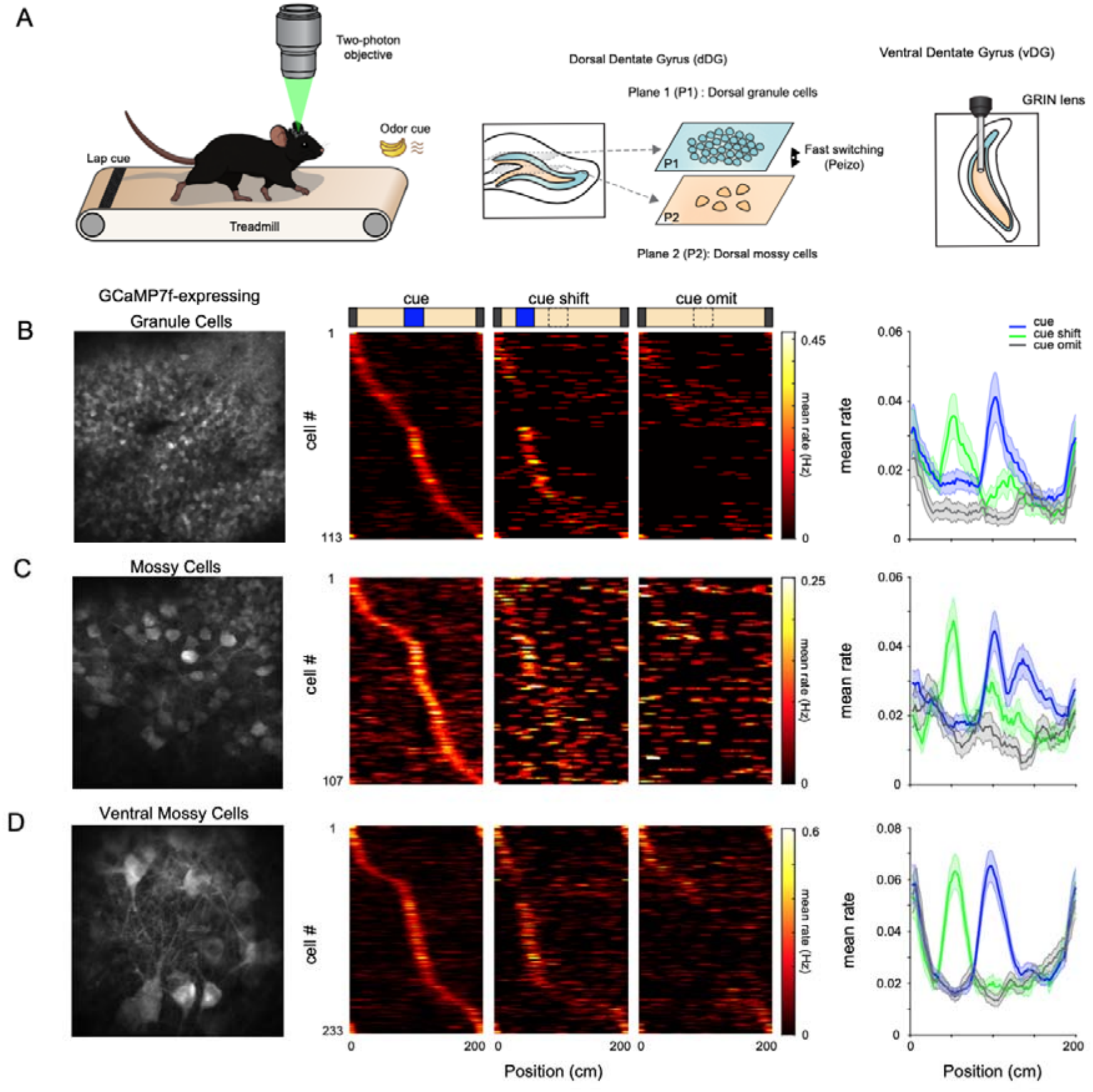
Cue evoked responses in granule cells and mossy cells. (A) Experimental schematic: Overview of the head-fixed imaging setup during spatial navigation on a treadmill with olfactory cue presentation. Schematics highlight two-plane two-photon imaging used for recording dorsal dentate gyrus populations, with simultaneous recording of dGCs and dMCs, alongside a gradient-index (GRIN) lens used for targeted imaging of ventral mossy cells (vMC) in a separate cohort. (B) Granule cells. (C) Dorsal mossy cells. (D) Ventral mossy cells. (B-D) Left: Representative two-photon field of view fluorescence images showing the morphology of recorded neurons. Middle: Spatial firing rates for spatially tuned neurons during cue, cue shift and cue omit sessions, sorted by peak activity along treadmill position. Right: position dependent mean firing rate of spatially tuned neurons during cue (blue), cue shift (green), and cue omit (gray) sessions, showing that cue-evoked response peaks shift in accordance with the displaced cue location across dGCs, dMCs, and vMCs.

To examine cue responses of ventral mossy cells (vMCs), which also provide input to dorsal GCs, we imaged calcium activity in response to the same olfactory cue, in a different set of mice (Fig.1D). Quantitative analysis revealed that ventral MC activity was also shifted toward earlier positions during shifted cue presentation. The peak position of the population-averaged activity profile moved from 97.68 ± 3.12 cm during regular cue presentation to 48.63 ± 3.73 cm during shifted cue presentation (mean shift = −49.05 ± 2.83 cm). The center of mass (COM), calculated for individual cells, showed a comparable shift from 96.74 ± 0.87 cm to 48.33 ± 1.04 cm (mean shift = −48.41 ± 0.90 cm; Fig. 1D, 233 cells from 19 sessions, 5 mice. The proportion of cue cells among place cells was 32.74% in dGCs (37/113 cells), 31.78% in dMCs (34/107 cells), and 42.92% in vMCs (100/233 cells No significant difference in cue cell proportion was observed among the three cell populations (likelihood ratio test, χ²(2) = 0.100, p = 0.951). Pairwise comparisons also revealed no significant differences between regions (Wald tests with Holm correction, all adjusted p ≥ 1.000). Ventral MCs showed comparable cue responses to dorsal GCs and MCs, showing that cue cells are present in both dorsal and ventral mossy cells, and thus may modulate dorsal GC responses to environmental cues such as the spatial olfactory cue.

### Mossy cell optogenetic activation suppresses granule cell activity

Mossy cells have been found to provide recurrent excitation to granule cells through direct glutamatergic connections to granule cell dendrites within the dentate inner molecular layer (IML), as well as activating inhibitory interneurons in the region. While previous work has shown that chemogenetic or optogenetic excitation of mossy cells leads to granule cell suppression^17,25^, the effect of mossy cells on granule cell responses to specific environmental stimuli during behavior remains unknown. In order to determine the net effect of MCs on GC responses to spatial cues, we optogenetically excited either dorsal or ventral MCs with the red-shifted excitatory opsins Chrimson or bReaChES while recording dorsal GC calcium responses during the spatial cue task (Fig. 2A,B). When we administered red-light optogenetic stimulation in an epoch coinciding with the period of maximal MC responses to the same olfactory cue in our 2-plane imaging experiments above (∼4s in duration), we found that GC cue responses were strongly suppressed by MC activity. Stimulation of dorsal mossy cells significantly reduced GC responses to the olfactory cue during cue + opto laps compared with cue laps, with a 50.16% reduction in peak activity (Wilcoxon signed-rank test, p = 2.66 × 10⁻¹¹) and a 60.72% reduction in mean activity (AUC; Wilcoxon signed-rank test, p = 1.97 × 10⁻¹). Spontaneous activity in GCs was also significantly reduced during opto alone laps (without the olfactory cue) compared with cue-omitted laps without optogenetic stimulation, with a 24.55% reduction in peak activity (Wilcoxon signed-rank test, p = 6.40 × 10⁻³) and a 29.80% reduction in mean activity (AUC; Wilcoxon signed-rank test, p = 1.02 × 10⁻³; Fig. 2D, 225 cells from 11 sessions, 11 mice). To further characterize the spatial distribution of GC response suppression, we calculated position-dependent differences in firing rates (Δ firing rate; cue + opto minus cue laps) across 20 spatial bins (10 cm per bin) along the treadmill after matching lap numbers within each session using 1,000 iterations of random lap sampling (Fig. 2B). Decreased average firing rates in this measure indicated that optogenetic stimulation suppressed GC firing responses during cue + opto laps compared with cue-only laps. Similar effects were observed when we excited ventral mossy cells with Chrimson. Ventral MC stimulation significantly reduced GC responses to the olfactory cue during cue + opto laps compared with cue laps, with a 37.98% reduction in peak activity (Wilcoxon signed-rank test, p = 3.08 × 10⁻) and a 54.61% reduction in mean activity (AUC; Wilcoxon signed-rank test, p = 4.80 × 10⁻¹²). GC spontaneous activity was also significantly reduced during opto alone laps compared with cue-omitted laps without optogenetic stimulation, with a 25.29% reduction in peak activity (Wilcoxon signed-rank test, p = 2.54 × 10⁻³) and a 43.20% reduction in mean activity (AUC; Wilcoxon signed-rank test, p = 1.18 × 10⁻; Fig. 2D, 138 cells from 5 sessions, 5 mice). Consistent with our dorsal mossy cell stimulation results, position-dependent firing rates also revealed pronounced suppression around the olfactory cue location during vMC opto stimulation (Fig. 2D). This finding supports previous work showing that the net effect of mossy cell activity is inhibitory to granule cells, even in conditions of strong GC excitation by an external sensory cue.

**Figure 2.**
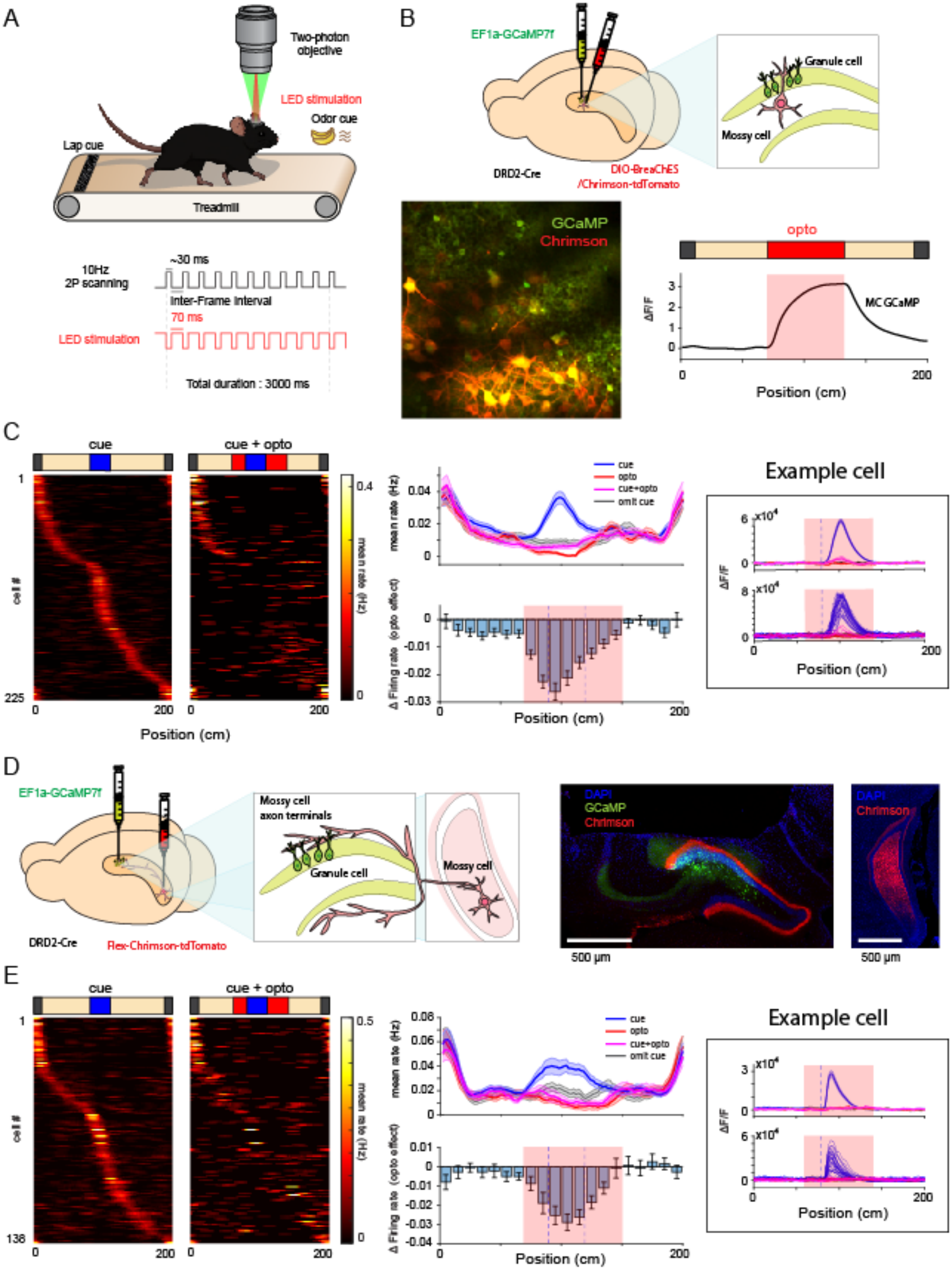
Dorsal granule cell (dGC) cue responses during mossy cell (MC) optogenetic stimulation. (A) Experimental setup for head-fixed two-photon calcium imaging with optogenetic stimulation, showing a schematic of localized LED delivery and the temporal alignment of the LED stimulation window during 10 Hz two-photon scanning and representative ΔF/F calcium response traces of mossy cells following optogenetic stimulation. (B) dGC population dynamics during local dMC excitation. Viral injection schematic and representative two-photon image showing GCaMP6s expression in dGCs and Chrimson-tdTomato expression in local dMCs. (C) Left: spatial firing rates for spatially tuned neurons during cue and cue with optogenetic stimulation sessions, sorted by peak activity along treadmill position. Middle : position-dependent mean firing rate of spatially tuned neurons during cue (blue), cue with opto (magenta), opto only (red), and cue omit (gray) sessions (top), and the corresponding firing rate difference (Δ firing rate: cue with opto-cue) across treadmill positions, showing negative values (bottom). Right: representative cell firing traces showing the suppression of cue-evoked responses during optogenetic excitation. (D) dGC population dynamics during distal vMC optogenetic excitation. Viral injection schematic and representative confocal images showing GCaMP6s expression in dGCs, vMC axonal terminals in the dorsal inner molecular layer (IML) (left), and Chrimson-tdTomato expression in distal vMCs (right). (E) Spatial and position-dependent firing rates are analyzed as in (B). The corresponding firing rate difference (Δ firing rate) across treadmill positions shows negative values. Representative cell firing traces show suppression of cue-evoked responses during distal vMC optogenetic excitation.

### Mossy cells differentially regulate PV and SST interneurons

While it is clear that mossy cells may influence GC information processing by activation of inhibitory networks, it remains unknown which populations of interneurons are responsible for these effects. The DG and underlying hilus are the home to scores of different subtypes of inhibitory interneurons with dramatically different morphology, intrinsic electrophysiological properties, and function, with implications to their role in DG computations. We chose to examine the effect of mossy cell stimulation on two main classes of interneurons, soma-targeting, fast spiking cells expressing parvalbumin (PV; Fig. 3A,127 cells from 27 sessions, 4 mice), and dendrite-targeting, regular spiking somatostatin expressing cells (SST; Fig. 3C, 68 cells from 22 sessions, 5 mice). While both classes of interneurons showed some response to the olfactory cue, excitation of vMCs led to a significantly higher response in cells labeled in SST-Cre mice. In PV interneurons, mossy cell stimulation significantly reduced activity during cue + opto laps compared with cue laps, with a 27.76% reduction in peak activity (Wilcoxon signed-rank test, p = 6.91 × 10⁻³) and a 41.51% reduction in mean activity (AUC; Wilcoxon signed-rank test, p = 5.61 × 10⁻). In contrast, PV interneuron activity during opto alone laps did not significantly differ from that during cue-omitted laps (Wilcoxon signed-rank test; peak activity, p = 0.48; AUC, p = 0.98). To further examine the spatial distribution of PV interneuron responses, we analyzed position-dependent firing rates. This analysis revealed suppression of PV cell activity during the MC optogenetic stimulation period with the strongest reduction occurring around the olfactory cue location (Fig. 3B). In SST interneurons, vMC stimulation slightly increased peak activity during cue + opto laps compared with cue laps (38.02% increase, Wilcoxon signed-rank test, p = 0.02), whereas mean activity (AUC) did not differ significantly (22.37% increase, Wilcoxon signed-rank test, p = 0.30). Although overall magnitude remained comparable between cue + opto and cue laps, ventral mossy cell stimulation shifted SST interneuron activity toward earlier positions along the 200 cm belt: the mean peak position across individual SST interneurons moved from 113.5 ± 2.5 cm in cue laps to 100.8 ± 3.4 cm in cue + opto laps (mean shift = −12.6 ± 3.7 cm; Wilcoxon signed-rank test, p = 1.65 × 10⁻³; Kolmogorov–Smirnov test, p = 1.31 × 10⁻), accompanied by an earlier shift in center of mass (from 112.8 ± 1.9 to 105.9 ± 2.5 cm; mean shift = −6.9 ± 2.9 cm; Wilcoxon signed-rank test, p = 0.02). During opto alone laps, SST interneuron peak activity was significantly higher than during cue-omitted laps (59.80% increase, Wilcoxon signed-rank test, p = 0.03), whereas mean activity (AUC) did not differ significantly (Wilcoxon signed-rank test, p = 0.08). Position-dependent firing-rate analysis further revealed a bidirectional pattern of SST interneuron activity associated with ventral mossy cell stimulation. Positive firing rate differences peaked around the cue onset, followed by a transition to negative differences, consistent with the earlier shift in response position during mossy cell stimulation (Fig. 3D). This finding suggests that while mossy cells can exert a role to inhibit GC spontaneous and cue-evoked activity, the main effect of ventral mossy cells may be to promote dendritic inhibition of dorsal GCs via SST interneurons.

**Figure 3.**
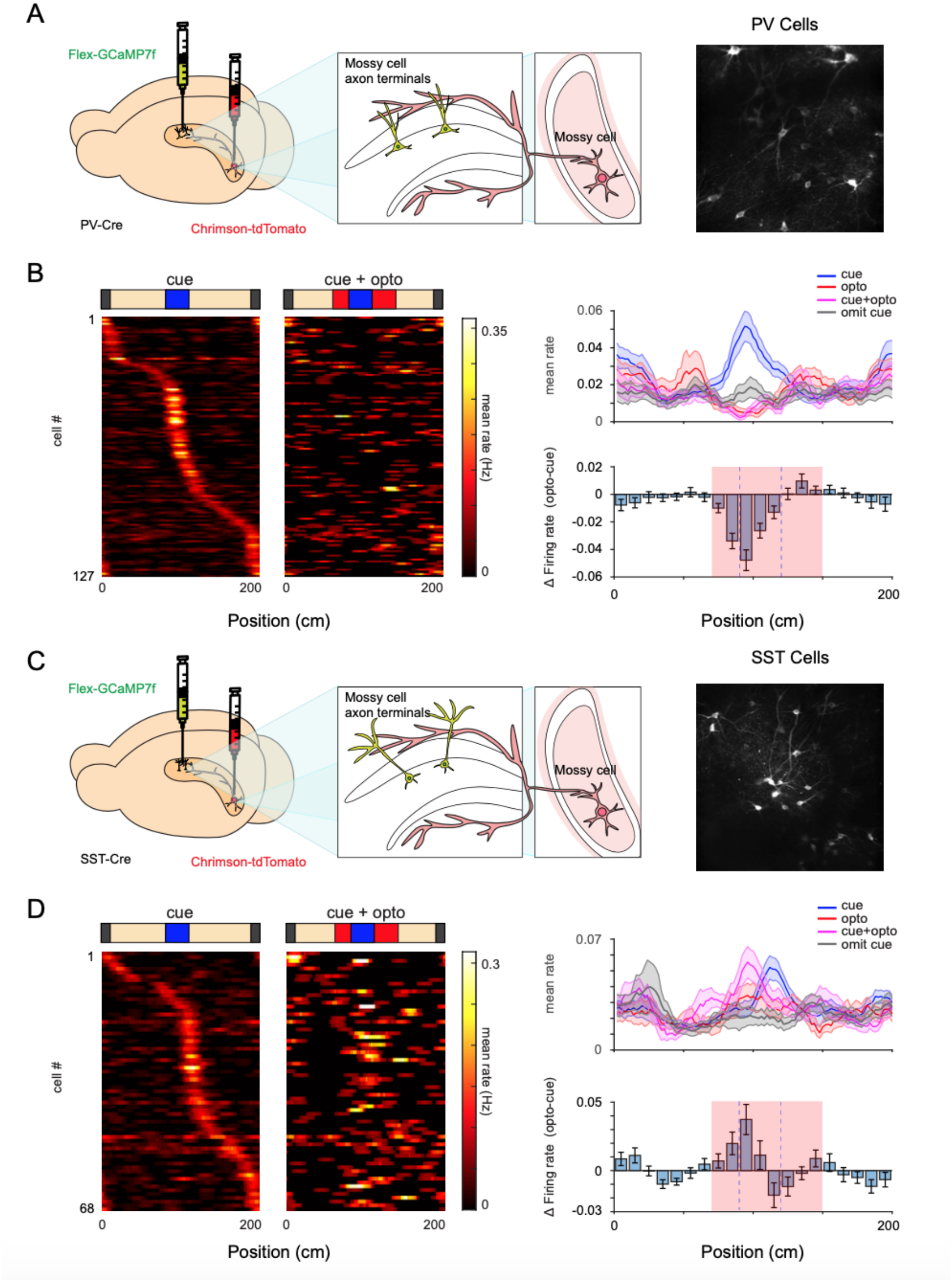
Dorsal PV vs SST cell cue responses during ventral MC (vMC) optogenetic excitation. (A) PV neuron population dynamics during distal vMC excitation. Viral injection schematic and representative confocal image showing GCaMP6s expression in PV neurons, vMC axonal terminals in the dorsal inner molecular layer (IML), and Chrimson-tdTomato expression in distal vMCs, along with representative two-photon field-of-view fluorescence images showing the morphology of recorded PV neurons. (B) Left: spatial firing rates for spatially tuned neurons during cue and cue with optogenetic stimulation sessions, sorted by peak activity along treadmill position. Right: position-dependent mean firing rate of spatially tuned neurons during cue (blue), cue with opto (magenta), opto only (red), and cue omit (gray) sessions (top), and the corresponding firing rate difference (Δ firing rate: cue with opto-cue) across treadmill positions, showing predominantly negative values (bottom). (C) SST neuron population dynamics during distal vMC excitation. Viral injection schematic and representative confocal image showing GCaMP6s expression in SST neurons, vMC axonal terminals in the dorsal IML, and Chrimson-tdTomato expression in distal vMCs, along with representative two-photon field-of-view fluorescence images showing the morphology of recorded SST neurons. (D) Spatial and position-dependent firing rates are analyzed as in (B), where the mean firing rate peak during cue with opto (magenta) shifts slightly forward relative to the cue session (blue). Consequently, the corresponding firing rate difference (Δ firing rate) transitions from positive to negative across the cue window.

### Dorsal and ventral mossy cells differentially regulate granule cell responses

While we observed a large net inhibitory effect of both dMC and vMC optogenetic stimulation on GC cue responses, the strong, synchronous nature of optogenetic excitation could mask potentially weaker and more sparse excitatory effects of mossy cells on GC activity. We therefore performed experiments to inhibit dMC and vMC inputs to dorsal GCs with the inhibitory opsin ArchT while measuring GC cue responses in the spatial cue task. Similar to above experiments with optogenetic excitation of mossy cells, we gave optogenetic LED stimulation in a period overlapping the middle olfactory cue location on intermittent laps on the treadmill, when these cells tend to be active in our initial mossy cell imaging experiments using this task. Inhibition of dorsal mossy cells led to a weak increase in cue-related activity of dorsal GCs, with a 9.14% increase in peak activity (Wilcoxon signed-rank test, p = 1.06 × 10⁻²), consistent with a net inhibitory effect of local mossy cell inputs to granule cells. In contrast, mean activity (AUC) did not differ significantly (Wilcoxon signed-rank test, p = 0.41; Fig. 4B, 735 cells from 24 sessions, 4 mice). Position-dependent firing rate analysis further revealed increased GC activity around the cue location during dMC opto inhibition, consistent with the increase in cue-related GC responses (Fig. 4B).

**Figure 4.**
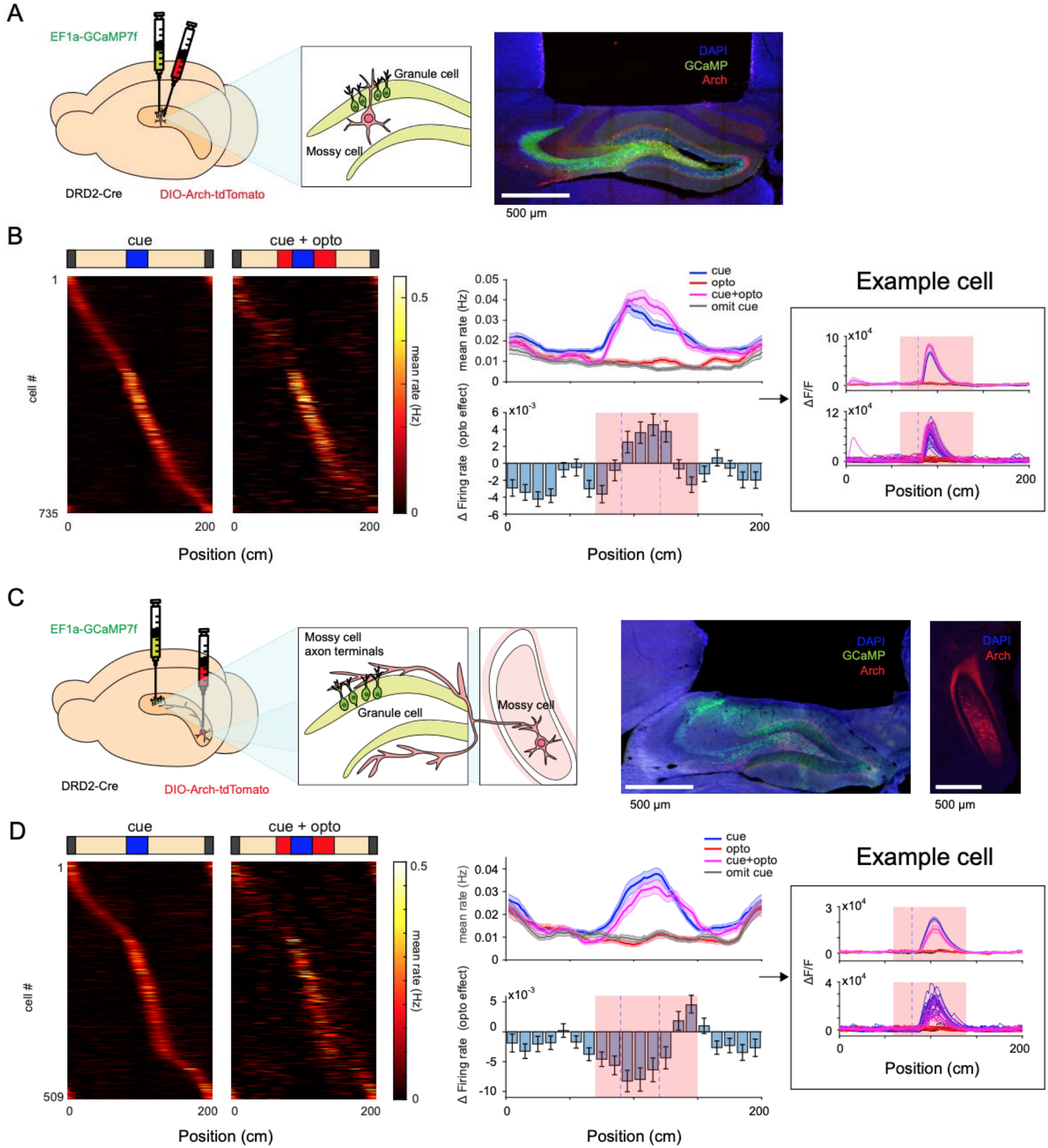
Dorsal granule cell (dGC) cue responses during mossy cell (MC) optogenetic inhibition. (A) dGC population dynamics during local dMC inhibition. Viral injection schematic and representative confocal image showing GCaMP6s expression in dGCs and Arch-tdTomato expression in local dMCs. (B) Left: spatial firing rates for spatially tuned neurons during cue and cue with optogenetic stimulation sessions, sorted by peak activity along treadmill position. Middle: position-dependent mean firing rate of spatially tuned neurons during cue (blue), cue with opto (magenta), opto only (red), and cue omit (gray) sessions (top), and the corresponding firing rate difference (Δ firing rate: cue with opto-cue)) across treadmill positions, showing positive values reflecting enhanced firing during the cue window (bottom). Right: representative cell firing traces showing a moderate increase (disinhibition) of cue-evoked responses during optogenetic inhibition. (C) dGC population dynamics during distal vMC optogenetic inhibition. Viral injection schematic and representative confocal images showing GCaMP6s expression in dGCs, vMC axonal terminals in the dorsal inner molecular layer (IML), and Arch-tdTomato expression in distal vMCs. (D) spatial and position-dependent firing rates are analyzed as in (B), with the corresponding firing rate difference showing negative values predominantly during the optogenetic stimulation and cue presentation windows. Representative cell firing traces show a slight reduction of cue-evoked responses during optogenetic inhibition, reflecting the loss of its long-range excitatory input along the axis.

Despite the disinhibitory effect of dMC inhibition on GC cue responses, optogenetic inhibition of mossy cells had a small inhibitory effect immediately before cue onset. This suggests that in addition to providing inhibition of GC cue responses in the dorsal DG, local MCs may help promote predictive GC firing immediately before the cue. In contrast, inhibition of ventral mossy cell axons had the net effect of decreasing GC cue responses (during cue + opto laps compared with cue laps, with a 6.68% reduction in peak activity (Wilcoxon signed-rank test, p = 1.09 × 10⁻³) and a 12.11% reduction in mean activity (AUC; Wilcoxon signed-rank test, p = 1.14 × 10⁻; Fig. 4D, 509 cells from 31 sessions, 6 mice). In contrast, activity during opto alone laps did not significantly differ from that during cue-omitted laps (Wilcoxon signed-rank test; peak activity, p = 0.59; AUC, p = 0.15). Position-dependent firing rates further illustrated the reduction in GC activity around the olfactory cue location and diminishing after the cue (Fig. 4D). This indicates that while strong optogenetic excitation of vMCs leads to inhibition of dorsal GCs, vMC optogenetic inhibition shows that the net effect of this population during a spatial cue is excitatory.

## DISCUSSION

Mossy cells of the hippocampal dentate gyrus play a role in novelty detection^22^, contextual encoding^26,27^, and regulation of seizure activity^18^ yet it is still unclear precisely how they exert their effects on dentate granule cells. In this work, we have used calcium imaging and optogenetics to examine the circuit effects of hilar mossy cells on sensory encoding in the dentate gyrus. By utilizing a behavioral paradigm with precise spatial sensory input known to activate dentate granule cells, combined with cell-type specific optogenetic stimulation, we have determined specific circuit effects of mossy cells on granule cell activity in response to a real-world spatial stimulus.

We performed simultaneous two-plane multiphoton imaging of calcium activity in granule cells and underlying mossy cells in the dorsal dentate gyrus during a treadmill spatial cue task, and found that mossy cells responded to the sensory cue in a similar manner as nearby granule cells, as did ventral mossy cells imaged independently. This is likely due to the fact that mossy cells receive their major inputs from granule cell mossy fibers, and thus their basic response properties are likely inherited from these granule cells. Dorsal mossy cells however showed a prominent second peak of activity following cue administration that was absent in granule cells recorded at the same time, indicating that this activity was not the direct result of granule cell inputs. One possible source of this activity is sustained bursting activity in mossy cells due to GC cue-related inputs, however mossy cells also receive prominent neuromodulatory input which could provide an alternate source for this second peak in cue-related calcium activity. The relative absence of GC activity in this epoch also indicates that MC long-latency cue-related activity does not have a feedback excitatory effect on local GCs, which suggests that MCs may alternately lead to inhibition of local GC long-latency cue responses. Such a mechanism in local MCs could play a role in limiting the temporal extent of GC activity in response to environmental cues, which may aid in the precision of DG activity during memory formation or retrieval.

We further examined the effect of mossy cells on granule cell spatial cue responses by optogenetically stimulating MC activity during an epoch surrounding the cue when MCs were observed to be typically active in this task, while recording GC calcium responses. We found that optogenetic stimulation of both dorsal and ventral mossy cells during a spatial sensory cue had the effect of strongly inhibiting GC cue responses, in agreement with previous work showing the impact of MCs on driving inhibitory interneurons in the region. Opto-stimulation of dorsal MCs however was able to completely eliminate both GC responses to the spatial cue, as well as spontaneous activity in non-cue responsive GCs, suggesting that the resulting inhibition could be mediated by soma-targeting interneurons, for example parvalbumin-expressing basket cells. In contrast, ventral optogenetic stimulation had a much weaker effect on spontaneous activity, which suggests less contribution of soma-targeting interneurons. This effect however could also be explained by the fact that our dorsal optogenetic stimulation likely affected both somata and axons of the local MCs, while ventral opto-stimulation stimulated only axons from these distant vMCs.

To determine the source of GC inhibition due to MC stimulation, we imaged calcium activity in populations of soma targeting PV-expressing interneurons or dendrite-targeting somatostatin (SST) expressing interneurons during optogenetic stimulation of ventral MC axons in dorsal DG.

Since PV and SST expressing interneurons comprise multiple anatomically and functionally distinct subclasses in the hippocampus^28–30^, our analyses included all labeled PV- and SST-expressing cells within the hilar region rather than distinguishing between specific interneuron subclasses. While we were not able to perform similar experiments in dorsal MCs due to interference of the two AAVs necessary to express GCaMP and opto-proteins, we found that stimulation of ventral MC axons had a greater stimulatory effect on SST neurons than PV neurons, in agreement with our observation that ventral MC stimulation had a weaker effect on GC spontaneous activity than dorsal stimulation. This is consistent with work in hippocampal slices that has shown that dorsal MCs on average stimulated PV neurons to a greater extent than ventral MCs^22^ and suggests that local dorsal MCs may play a greater role in gain control of GC responses, while distant ventral MCs may exert their inhibitory effects at the level of dendritic input or integration.

Since the strong synchronous activation due to opto-stimulation may mask weaker or more sparse excitatory effects of MCs on GC activity, we performed opto-inhibition of dorsal or ventral MCs while recording GC responses in the spatial cue task. By inhibiting MCs with ArchT in a period overlapping the spatial olfactory cue when we found MCs to be responsive previously, we found that dorsal MC inhibition had a largely disinhibitory effect on GC responses to the cue, in agreement with our previous finding of strong inhibition from dMC opto-stimulation. However, we also observed a small inhibitory effect of dorsal MC opto-inhibition immediately prior to the cue. This suggests that while local dorsal MCs have mostly inhibitory effects at longer latencies, MCs may prime GC cue responses in a predictive fashion.

In contrast, opto-inhibition of ventral MC axons had the overall effect of inhibiting GC cue responses throughout the normal cue response epoch. While previous studies have demonstrated that chemogenetic activation of ventral MCs can drive activation in GCs *in vivo*^22^, and that MCs can directly excite GCs in slice electrophysiological recordings^19,31^, our findings extend these observations by demonstrating a facilitatory role of ventral MC projections in GC responses to a real-world sensory cue. This supports a model where local MCs may promote early activity in GCs in anticipation of a stimulus, but then serve as a mechanism for gain control of longer-latency GC activity, while distant MCs serve to integrate information from distant lamellae into GC encoding.

Mossy cells have been found to be more contextually modulated than granule cells^26^ which may result from integration of inputs from granule cells representing different environmental features such as spatial landmark cues. Our findings suggest that MCs from distant regions of the hippocampus may affect the activation of granule cell populations in a given context both by spreading activation but also potentially by sculpting GC activity through dendritic inhibition in a context-specific manner. The presence of substantial neuromodulatory input to MCs^32–34^ suggests that they may do so primarily in a state-dependent manner, for example in response to salient stimuli or in important behavioral contexts. Mossy cells have also been found to be selectively responsive to novel environmental exposure, and also affect behavioral responses to novelty^22^, which could relate to our findings.

Still, there are several limitations to the experiments as performed. First, while examining the effects of MC optogenetic excitation and inhibition on GC activity in response to spatial cues on a treadmill presents an opportunity to look at the role of MCs in responses to a natural stimulus, it is likely that such cue responses are due largely to inputs from the lateral entorhinal cortex (LEC). The LEC is thought to encode information about sensory cues and projects to granule cell dendrites in the outer molecular layer, and thus results may differ for GC activity due to other inputs such as those from the medial entorhinal cortex (MEC) which carry path integration information that drives GC spatial responses^23^. It therefore remains to be seen if similar results would be obtained when examining GC place cell activity during MC optogenetic modulation. We and other groups have however found that mossy cells respond to cues, suggesting that cue epochs represent a time when mossy cells may typically exert their influence on GCs.

Our experiments were also carried out exclusively in the dorsal dentate gyrus and examine the effects of inputs from local dorsal mossy cells and distant ventral mossy cells. Mossy cells from the ventral hippocampus have been found to express different molecular markers and to terminate within a different sublayer of the dentate inner molecular layer from those of dorsal mossy cells^20^ so it is also possible that the effects we have observed are not specific to distant mossy cells but rather specifically to ventral mossy cells. Since dorsal granule cells also receive projections from mossy cells in the contralateral hippocampus, further experiments can determine whether the responses we have observed from ventral mossy cells hold true with projections from distant mossy cells in the contralateral hippocampus as well.

Finally, we should note that in our comparisons of effects of optogenetic modulation of dorsal and ventral mossy cells on GC cue responses, we are potentially delivering different strengths of stimulation in dorsal and ventral experiments. In the case of dorsal mossy cell stimulation, we are likely stimulating both somata and axons of dorsal mossy cells, while during stimulation of mossy cells labeled in the ventral hippocampus we are only stimulating axons. Thus, in the future these experiments should be repeated with other opsins that may selectively affect synaptic release from axons, such as the mosquito opsin eOPN3^35^

Despite these shortcomings, we believe that this work provides the first examination of the precise impact of local and distant mossy cells on granule cell activity in response to natural stimuli *in vivo*. Together these experiments provide a closer look at the effects of mossy cells in dentate information processing, which helps understand the role of this unique neural population in memory and human neurological and psychiatric disorders.

## METHODS

### Animals

Experiments were conducted using standard laboratory mice (Mus musculus) at 12-20 weeks of age of both sexes, maintained on a typical 12 h light/dark cycle and housed within an institutional animal vivarium. All procedures were conducted with approval from the Institutional Animal Care and Use Committee of the New York State Psychiatric Institute (NYSPI).

Experimental mice were kept on a C57BL/6J background (Jackson Laboratory): two-plane GC and MC imaging was performed on wild-type C57BL/6J mice. Mice used for mossy cell optogenetic manipulation during granule cell imaging were hemizygous Drd2-Cre transgenic mice (MMRRC #032108-UCD) which express Cre recombinase in hilar mossy cells in both dorsal and ventral hippocampus (Gangarossa et al. 2012; Botterill et al. 2021). For experiments related to MC inputs onto interneuron subtypes, PV-Cre (Jax #17320) or SST-Cre (Jax #01304) mice were used.

### Virus injections

For 2-plane imaging of granule cells and mossy cells in the dorsal dentate gyrus, mice were injected with 200nL of AAV9-hSyn-GcaMP6s (10^12 cfu/mL) in the dorsal dentate gyrus (AP: -2.0, ML: -1.2, DV: -2.0 from bregma). Ventral mossy cell imaging was performed by injecting the ventral dentate gyrus of Drd2-Cre mice with AAV9-hSyn-FLEX-GCaMP7f (AP: -3.5, ML: -2.5, DV: -3.0 from bregma). In experiments consisting of optogenetic manipulation of mossy cells during granule cell imaging, Cre-inducible AAV5-EF1a-DIO-Chrimson-tdTomato, AAV-bReaChES-tdTomato, or AAV5-CAG-DIO-ArchT-tdTomato were injected into the dorsal (AP: -2.0, ML: -1.2, DV: -2.0 from bregma) or ventral (AP: -3.5, ML: -2.5, DV: -3.0 from bregma) hilus of Drd2-Cre mice, to label mossy cells in these regions. Dorsal granule cells were labeled with AAV9-hSyn-GCaMP7f for calcium imaging, injected along with Cre-inducible optogenetic AAV for experiments focused on dorsal MCs, or alone for experiments on ventral MCs. Experiments on MC inputs to fast-spiking and dendrite targeting interneurons were performed in PV-Cre and SST-Cre mice, where AAV9-hSyn-FLEX-GCaMP7f was injected into dorsal hilus and AAV5-EF1a-DIO-Chrimson-tdTomato was injected into the ventral hilus as above.

### Surgical Implantation

We implanted cranial windows 2-3 weeks following AAV injection to allow two-photon imaging of calcium activity in head-fixed mice running on a treadmill. Surgical procedures were conducted as previously described^23^. Briefly, mice were anesthetized with isoflurane after dexamethasone injection (0.2 mg/kg, i.p.), and placed in a small animal stereotaxic apparatus. After a small incision and clearing of the dorsal cranial surface, a 3 mm craniotomy was drilled over the left dorsal hippocampus (AP: 2.0, ML: 2.0). Vacuum aspiration of the overlying cortex and the CA1 area of the hippocampus revealed the surface of the DG, where a 2.8 mm imaging cannula window was lowered and cemented into place, followed by a metal bar for head fixation. For ventral mossy cell imaging, mice were implanted with a GRIN lens (500 μm OD, 5mm length) in a similar manner but without aspiration of overlying tissue. In all experiments, mice were allowed to recover for 1 week before habituation to head fixation and training on treadmill running for behavioral two-photon imaging.

### In Vivo Two-Photon Calcium Imaging

In vivo two-photon imaging was performed on a Bruker Ultima II multiphoton microscope using a Spectraphysics InSight laser tuned to 940 nm. Images were acquired at 10 fps through a 10x objective lens (Nikon) and GaAsP (gallium arsenide phosphide) photomultiplier tubes, with a 2-4x digital zoom, controlled by PrairieView 5.4 software (Bruker). Imaging sessions consisted of 5-15 min sessions performed while the head-fixed mice ran on a motorized treadmill 2 m in length. For simultaneous 2-plane imaging of GCs and MCs, imaging was performed with a piezoelectric objective lens actuator (Bruker), over displacements of 50-80 μm, optimized to capture mostly granule cells or mossy cells in each plane. From all experiments, image stacks were motion-corrected (NoRMCorr) and filtered using custom software (MATLAB). Calcium signals were extracted from individual neurons with the CaImAn NMF package (Simons Foundation).

### Behavioral Paradigm and Optogenetic Manipulation

Head-fixed behavioral imaging consisted of 15-20 min sessions where the head restrained mice ran on a 2 m treadmill track, motorized at a speed of 10 cm/sec. To examine the impact of mossy cell optogenetic excitation or inhibition on granule cell responses, we administered a 1 sec pulse of an isoamyl acetate (IAA, banana) scent in the middle of the treadmill track, which we have previously observed to strongly drive granule cell firing^23^. On intermittent laps on the track, normal middle-cue olfactory stimulation was accompanied by optogenetic stimulation of excitatory (Chrimson^36^ or BreaChES^37^) or inhibitory (ArchT^38^) opsins. Optogenetic stimulation consisted of 10 mW red full-field stimulation (605 nm) timed to the inter-frame interval of two-photon imaging frames at 10 fps (70% duty cycle), using a custom-built system, to allow for near-simultaneous optogenetic stimulation and calcium imaging. Normal cue and intermittent cue + opto laps were interspersed with opto-alone and cue-omitted (no-cue/no-opto) laps to determine effects of cue and optogenetic stimulation alone. Responses were quantified in putative single neurons using internal within-session comparisons between these trial types to determine the effect of mossy cell optogenetic manipulation on the firing of dentate granule cells and interneurons using custom analysis packages (MATLAB).

### Data Analysis and Statistics

Statistical analyses were performed in MATLAB, and summary data are presented as mean SEM unless otherwise noted. The proportions of cue cells among spatially tuned neurons were compared across dGCs, dMCs, and vMCs using a binomial generalized linear mixed-effects model (GLMM) with region as a fixed effect and session as a random intercept. The overall effect of the region was assessed using a likelihood ratio test. Pairwise comparisons were performed using odds ratios, with p-values adjusted for multiple comparisons using the Holm method.

Comparisons of response magnitudes, including peak activity and area under the curve (AUC), between different lap types were performed using the two-sided Wilcoxon signed-rank test based on paired measurements from individual cells. For SST interneurons, comparisons of individual-cell peak positions and center of mass (COM) between cue and cue + opto conditions were performed using the two-sided Wilcoxon signed-rank test. Differences in peak position distributions between cue and cue + opto conditions in SST interneurons were additionally assessed using the two-sample Kolmogorov–Smirnov test. For position-dependent firing-rate analyses, lap numbers were matched within each session by randomly sampling laps from the condition with more laps to match the number of laps in the condition with fewer laps. This procedure was repeated 1,000 times, and the resulting position-dependent firing-rate differences were averaged across iterations.

## ACKNOWLEDGEMENTS

This work was supported by NINDS R01NS142123 (PI: Lacefield).

## REFERENCES

1 O’Keefe, J. & Dostrovsky, J. The hippocampus as a spatial map. Preliminary evidence from unit activity in the freely-moving rat. Brain Res 34, 171–175 (1971). 10.1016/0006-8993(71)90358-1

2 Amaral, D. G., Scharfman, H. E. & Lavenex, P. The dentate gyrus: fundamental neuroanatomical organization (dentate gyrus for dummies). Prog Brain Res 163, 3–22 (2007). 10.1016/S0079-6123(07)63001-5

3 Gilbert, P. E., Kesner, R. P. & DeCoteau, W. E. Memory for spatial location: role of the hippocampus in mediating spatial pattern separation. J Neurosci 18, 804–810 (1998). 10.1523/JNEUROSCI.18-02-00804.1998

4 Leutgeb, J. K., Leutgeb, S., Moser, M. B. & Moser, E. I. Pattern separation in the dentate gyrus and CA3 of the hippocampus. Science 315, 961–966 (2007). 10.1126/science.1135801

5 Yassa, M. A. & Stark, C. E. Pattern separation in the hippocampus. Trends Neurosci 34, 515–525 (2011). 10.1016/j.tins.2011.06.006

6 Rolls, E. T. The mechanisms for pattern completion and pattern separation in the hippocampus. Front Syst Neurosci 7, 74 (2013). 10.3389/fnsys.2013.00074

7 Rolls, E. T. Pattern separation, completion, and categorisation in the hippocampus and neocortex. Neurobiol Learn Mem 129, 4–28 (2016). 10.1016/j.nlm.2015.07.008

8 Kassab, R. & Alexandre, F. Pattern separation in the hippocampus: distinct circuits under different conditions. Brain Struct Funct 223, 2785–2808 (2018). 10.1007/s00429-018-1659-4

9 Witter, M. P. The perforant path: projections from the entorhinal cortex to the dentate gyrus. Prog Brain Res 163, 43–61 (2007). 10.1016/S0079-6123(07)63003-9

10 Kesner, R. P. An analysis of dentate gyrus function (an update). Behav Brain Res 354, 84–91 (2018). 10.1016/j.bbr.2017.07.033

11 Hainmueller, T. & Bartos, M. Dentate gyrus circuits for encoding, retrieval and discrimination of episodic memories. Nat Rev Neurosci 21, 153–168 (2020). 10.1038/s41583-019-0260-z

12 Scharfman, H. E. & Myers, C. E. Hilar mossy cells of the dentate gyrus: a historical perspective. Front Neural Circuits 6, 106 (2012). 10.3389/fncir.2012.00106

13 Scharfman, H. E. The enigmatic mossy cell of the dentate gyrus. Nat Rev Neurosci 17, 562–575 (2016). 10.1038/nrn.2016.87

14 Jinde, S., Zsiros, V. & Nakazawa, K. Hilar mossy cell circuitry controlling dentate granule cell excitability. Front Neural Circuits 7, 14 (2013). 10.3389/fncir.2013.00014

15 Kecskes, A., Czeh, B. & Kecskes, M. Mossy cells of the dentate gyrus: Drivers or inhibitors of epileptic seizures? Biochim Biophys Acta Mol Cell Res 1869, 119279 (2022). 10.1016/j.bbamcr.2022.119279

16 Seress, L. et al. Survival of mossy cells of the hippocampal dentate gyrus in humans with mesial temporal lobe epilepsy. J Neurosurg 111, 1237–1247 (2009). 10.3171/2008.11.JNS08779

17 Bui, A. D. et al. Dentate gyrus mossy cells control spontaneous convulsive seizures and spatial memory. Science 359, 787–790 (2018). 10.1126/science.aan4074

18 Botterill, J. J. et al. An Excitatory and Epileptogenic Effect of Dentate Gyrus Mossy Cells in a Mouse Model of Epilepsy. Cell Rep 29, 2875–2889 e2876 (2019). 10.1016/j.celrep.2019.10.100

19 Bernstein, H. L. et al. Field EPSPs of Dentate Gyrus Granule Cells Studied by Selective Optogenetic Activation of Hilar Mossy Cells in Hippocampal Slices. Hippocampus 35, e23652 (2025). 10.1002/hipo.23652

20 Botterill, J. J., Gerencer, K. J., Vinod, K. Y., Alcantara-Gonzalez, D. & Scharfman, H. E. Dorsal and ventral mossy cells differ in their axonal projections throughout the dentate gyrus of the mouse hippocampus. Hippocampus 31, 522–539 (2021). 10.1002/hipo.23314

21 Houser, C. R., Peng, Z., Wei, X., Huang, C. S. & Mody, I. Mossy Cells in the Dorsal and Ventral Dentate Gyrus Differ in Their Patterns of Axonal Projections. J Neurosci 41, 991–1004 (2021). 10.1523/JNEUROSCI.2455-20.2020

22 Fredes, F. et al. Ventro-dorsal Hippocampal Pathway Gates Novelty-Induced Contextual Memory Formation. Curr Biol 31, 25–38 e25 (2021). 10.1016/j.cub.2020.09.074

23 Tuncdemir, S. N. et al. Parallel processing of sensory cue and spatial information in the dentate gyrus. Cell Rep 38, 110257 (2022). 10.1016/j.celrep.2021.110257

24 Jung, D. et al. Dentate granule and mossy cells exhibit distinct spatiotemporal responses to local change in a one-dimensional landscape of visual-tactile cues. Sci Rep 9, 9545 (2019). 10.1038/s41598-019-45983-6

25 Wang, K. Y. et al. Elevation of hilar mossy cell activity suppresses hippocampal excitability and avoidance behavior. Cell Rep 36, 109702 (2021). 10.1016/j.celrep.2021.109702

26 Danielson, N. B. et al. In Vivo Imaging of Dentate Gyrus Mossy Cells in Behaving Mice. Neuron 93, 552–559 e554 (2017). 10.1016/j.neuron.2016.12.019

27 Huang, L. W., Torelli, F., Chen, H. L. & Bartos, M. Context and space coding in mossy cell population activity. Cell Rep 43, 114386 (2024). 10.1016/j.celrep.2024.114386

28 Pelkey, K. A. et al. Hippocampal GABAergic Inhibitory Interneurons. Physiol Rev 97, 1619–1747 (2017). 10.1152/physrev.00007.2017

29 Que, L., Lukacsovich, D., Luo, W. & Foldy, C. Transcriptional and morphological profiling of parvalbumin interneuron subpopulations in the mouse hippocampus. Nat Commun 12, 108 (2021). 10.1038/s41467-020-20328-4

30 Chamberland, S. et al. Functional specialization of hippocampal somatostatin-expressing interneurons. Proc Natl Acad Sci U S A 121, e2306382121 (2024). 10.1073/pnas.2306382121

31 Abdulmajeed, W. I. et al. Connectivity and synaptic features of hilar mossy cells and their effects on granule cell activity along the hippocampal longitudinal axis. J Physiol 600, 3355–3381 (2022). 10.1113/JP282804

32 Etter, G. & Krezel, W. Dopamine D2 receptor controls hilar mossy cells excitability. Hippocampus 24, 725–732 (2014). 10.1002/hipo.22280

33 Yeh, C. Y. et al. Mossy Cells Control Adult Neural Stem Cell Quiescence and Maintenance through a Dynamic Balance between Direct and Indirect Pathways. Neuron 99, 493–510 e494 (2018). 10.1016/j.neuron.2018.07.010

34 Gulfo, M. C. et al. Dopamine D2 receptors in hilar mossy cells regulate excitatory transmission and hippocampal function. Proc Natl Acad Sci U S A 120, e2307509120 (2023). 10.1073/pnas.2307509120

35 Mahn, M. et al. Efficient optogenetic silencing of neurotransmitter release with a mosquito rhodopsin. Neuron 109, 1621–1635 e1628 (2021). 10.1016/j.neuron.2021.03.013

36 Klapoetke, N. C. et al. Independent optical excitation of distinct neural populations. Nat Methods 11, 338–346 (2014). 10.1038/nmeth.2836

37 Kim, C. K. et al. Simultaneous fast measurement of circuit dynamics at multiple sites across the mammalian brain. Nat Methods 13, 325–328 (2016). 10.1038/nmeth.3770

38 Han, X. et al. A high-light sensitivity optical neural silencer: development and application to optogenetic control of non-human primate cortex. Front Syst Neurosci 5, 18 (2011). 10.3389/fnsys.2011.00018

